# Estradiol causally reduces loss aversion in human risky decision-making

**DOI:** 10.64898/2026.12.14.773685

**Authors:** A.B. Losecaat Vermeer, L. Zhang, S. Veselic, C. Gausterer, C. Eisenegger, C. Lamm

## Abstract

Loss aversion, the tendency to weigh losses more strongly than equivalent gains, is central to risky decision-making. Although estradiol has been linked to reward processing and risk-taking, its causal role in loss aversion remains unclear. Healthy men (*N* = 87) received a single dose of estradiol (2 mg) or placebo in a double-blind design and completed a mixed-gamble task and gain-only and loss-only control tasks that dissociate loss aversion from general risk attitudes. Estradiol increased acceptance of mixed but not gain-only or loss-only gambles. Computational modeling showed that estradiol reduced loss aversion, indicating that losses were weighted less strongly relative to gains, whereas effects on other risk parameters were small and inconsistent across model specifications. These findings provide causal evidence that acute estradiol influences risky choice in men primarily by reducing loss aversion, consistent with correlational findings in cycling women, and highlight a role for steroid hormones in the computational processes underlying decision-making under risk. Causal tests in women are needed to establish generalizability.

## Introduction

Loss aversion, the tendency to weigh losses more strongly than objectively equivalent gains (Kahneman & Tversky, 1979), is a central component of value-based decision-making and risk-taking. Loss aversion has been linked to real-life economic behaviors, financial decision-making, policy and health-related choices, and well-being. At the neural level, individual differences in loss aversion correlate with activity in brain regions such as the ventral striatum, including nucleus accumbens, ventromedial prefrontal cortex, and amygdala (Canessa et al., 2013; De Martino et al., 2010; Tom et al., 2007), target areas of neurochemical systems including dopamine (e.g. Knutson & Huettel, 2005) and steroid hormones. Despite its importance, relatively little is known about the neurobiological factors that contribute to individual differences in loss aversion.

One candidate neurobiological modulator is the steroid hormone estradiol. Although primarily known for its developmental and reproductive functions and widely used in synthetic form in oral contraceptives, estradiol has received increasing attention for its role in cognition, motivation, and decision-making (Cornil et al., 2012; Diekhof, 2018; Montoya et al., 2017; Yoest et al., 2014). Estradiol receptors are highly expressed in brain regions implicated in reward valuation and risky decision-making, including the ventral striatum and amygdala, core structures associated with loss aversion (Almey et al., 2015; Caldu & Dreher, 2007). Moreover, several studies in naturally cycling women have reported cycle-dependent differences in motivation (Yoest et al., 2014), reward processing (Bayer et al., 2013; Dreher et al., 2007; Thomas et al., 2014), reward and punishment learning (Bayer et al., 2020; Diekhof & Ratnayake, 2016; Veselic et al., 2021), temporal discounting (Smith et al., 2014), and risk-taking (Kurath & Mata, 2018; Lazzaro et al., 2016; Stanton, 2017). Consistent with this, hormonal manipulation studies have shown that estradiol can modulate reinforcement learning and reward-related neural responses (Bayer et al., 2020; Diekhof & Ratnayake, 2016; Joue et al., 2022; Thomas et al., 2014; Veselic et al., 2021).

Despite these findings, it remains unclear whether estradiol causally influences risky decision-making by altering loss aversion or other computational processes underlying choice. Most previous evidence comes from correlational studies comparing women across menstrual cycle phases or from studies examining chronic hormonal contraceptive use. These studies have produced mixed findings, with some reporting increased reward sensitivity (Diekhof & Ratnayake, 2016) and reduced loss aversion (Lazzaro et al., 2016) during phases associated with elevated estradiol levels, whereas others found no differences in value-based decision-making associated with long-term hormone exposure (Lewis et al., 2022; Zethraeus et al., 2009). Moreover, hormones that co-fluctuate alongside estradiol, such as progesterone, have also been associated with reward sensitivity and risk-taking, while inter-individual variation in endogenous hormone levels may further contribute to inconsistent findings (Derntl et al., 2014; Diekhof & Ratnayake, 2016). Together, these findings suggest that estradiol may influence risky decision-making by altering the valuation of potential rewards and punishments, but behavioral measures alone cannot identify which computational process is affected.

Importantly, changes in risky choice behavior can arise from different underlying decision processes. For instance, an increased willingness to accept risky options could reflect a reduced weighting of losses, increased sensitivity to gains, or both. Computational approaches, particularly those based on Prospect Theory (Liang et al., 2026; Sokol-Hessner et al., 2016; Tversky & Kahneman, 1992), allow risky decisions to be decomposed into separable parameters describing loss aversion, sensitivity to gains and losses, and choice consistency, thereby providing quantitative insight into the mechanisms underlying behavioral change. Identifying which latent decision processes are influenced by estradiol could therefore provide important insight into the endocrine mechanisms underlying risky decision-making. Based on previous evidence linking estradiol to both reward processing and risk-taking (Diekhof, 2018; Yuan et al., 2025), we formulated two competing hypotheses: Estradiol may either increase risk-taking by reducing loss aversion, resulting in a decreased relative weighting of losses compared with gains; alternatively, estradiol may primarily enhance sensitivity to rewards, leading to changes in the valuation of gains rather than losses.

To address this gap, we administered a single dose of estradiol (2mg) or placebo to healthy men in a randomized double-blind design. Men were selected to avoid potential confounding effects of naturally fluctuating ovarian hormones such as progesterone in women. Participants completed an established mixed-gamble task based on De Martino et al. (2010) together with a control task involving gain-only and loss-only gambles (“double-or-nothing” gambles), allowing us to dissociate estradiol effects on loss aversion from effects on more general risk attitudes. Mixed gambles require participants to weigh potential gains against potential losses within the same decision, whereas double-or-nothing gambles allow risk attitudes for the gain and loss domains to be examined separately. We subsequently applied hierarchical Bayesian computational modelling to dissociate effects on loss aversion from effects on utility curvature and choice consistency.

Estradiol may influence decision-making in part through interactions with dopaminergic systems. Animal and human studies suggest that estradiol can modulate dopamine signaling in mesolimbic and prefrontal circuits implicated in reward processing and reinforcement learning (Almey et al., 2015; Diekhof, 2018). Moreover, estradiol-related effects on cognition and reinforcement learning have been shown to depend on baseline dopamine function (Diekhof & Ratnayake, 2016; Jacobs & D’Esposito, 2011; Jakob et al., 2018; Smith et al., 2014; Veselic et al., 2021). We therefore explored whether common dopamine-related genetic polymorphisms associated with striatal dopamine function (dopamine transporter; DAT) and prefrontal dopamine function (catechol-O-methyltransferase; COMT) moderated estradiol’s effects on risky decision-making.

## Methods

### Participants

One hundred male volunteers participated in a larger randomized, placebo-controlled study (Veselic et al., 2021). The present manuscript reports unpublished risky decision-making data from this study. The first eight participants completed a different, earlier version of the gambling task and were not included in the present analyses, leaving 92 participants. All participants were pre-screened and had no history of psychiatric, neurological, or endocrine disease. They were not currently using, nor had they regularly used, marijuana, psychotropic drugs, or corticosteroids, and had not participated in a medical study within the four weeks preceding the study. Five participants (Estradiol: *n* = 3; Placebo: *n* = 2) showed little to no variability in their choices in the mixed gamble task (i.e., they accepted two or fewer gambles across all 256 trials) and were excluded from analysis. Such response patterns indicated near-complete insensitivity to the expected value of the gambles and prevented reliable estimation of the computational model parameters. The final sample consisted of 87 men (Estradiol: *n* = 43, age *M* = 25.19 years, *SD* = 3.56; Placebo: *n* = 44, age *M* = 24.61 years, *SD* = 3.59). All participants provided written informed consent and were financially compensated for their participation. The study procedure was performed in accordance with the Declaration of Helsinki and approved by the Medical Ethics Committee of University of Vienna (1918/2015).

### General procedure

The participants and overall study procedure have been described previously (Veselic et al., 2021). A brief overview is provided below.

Participants arrived at the lab on two separate days. On the first day, they filled out a series of personality questionnaires including demographics, provided DNA via a blood sample for genotyping, and were measured for their Body Mass Index (BMI) and body fat using a body composition monitor (Omron BF51). At the end of the first day, participants received a € 10 endowment to enhance the feeling of ownership of this money, which they could later lose in the experiment on day 2. They were instructed that this endowment was theirs to keep and to pay for any losses at the end of the risk task on the second test day.

The second day, at 10:00 a.m., participants arrived at the lab. After participants provided consent and received instructions of the procedure, they completed additional questionnaires assessing self-reported mood and personality traits (for details see, Veselic et al., 2021). Twenty minutes after arrival, participants provided the first saliva sample (t_0_), to assess baseline hormone concentrations. Next, participants were administered with estradiol or placebo by double-blind randomized assignment (section *Drug administration*). Participants waited in the lab for two hours to allow the drug to reach peak level, but during this time did not interact with others. Two hours post-administration, participants completed a second questionnaire assessing mood and provided a second saliva sample (t_120_). Mood-related measures were collected as part of the broader study protocol and have been reported previously (Veselic et al., 2021). To minimize diurnal hormone variability, the behavioral testing was time-locked to occur between 1:00-3:00 p.m. The risk paradigm was the last task included in a battery of cognitive tasks (reported elsewhere, e.g. Veselic et al., 2021). At the end, we assessed participants’ beliefs about whether they believed they had received estradiol or placebo via a binary choice, and their confidence about their answer on a scale from 0-100 (Table 1). After that, we paid them for participation and settled any gain or losses from the risk task using their endowment.

**Table 1.**
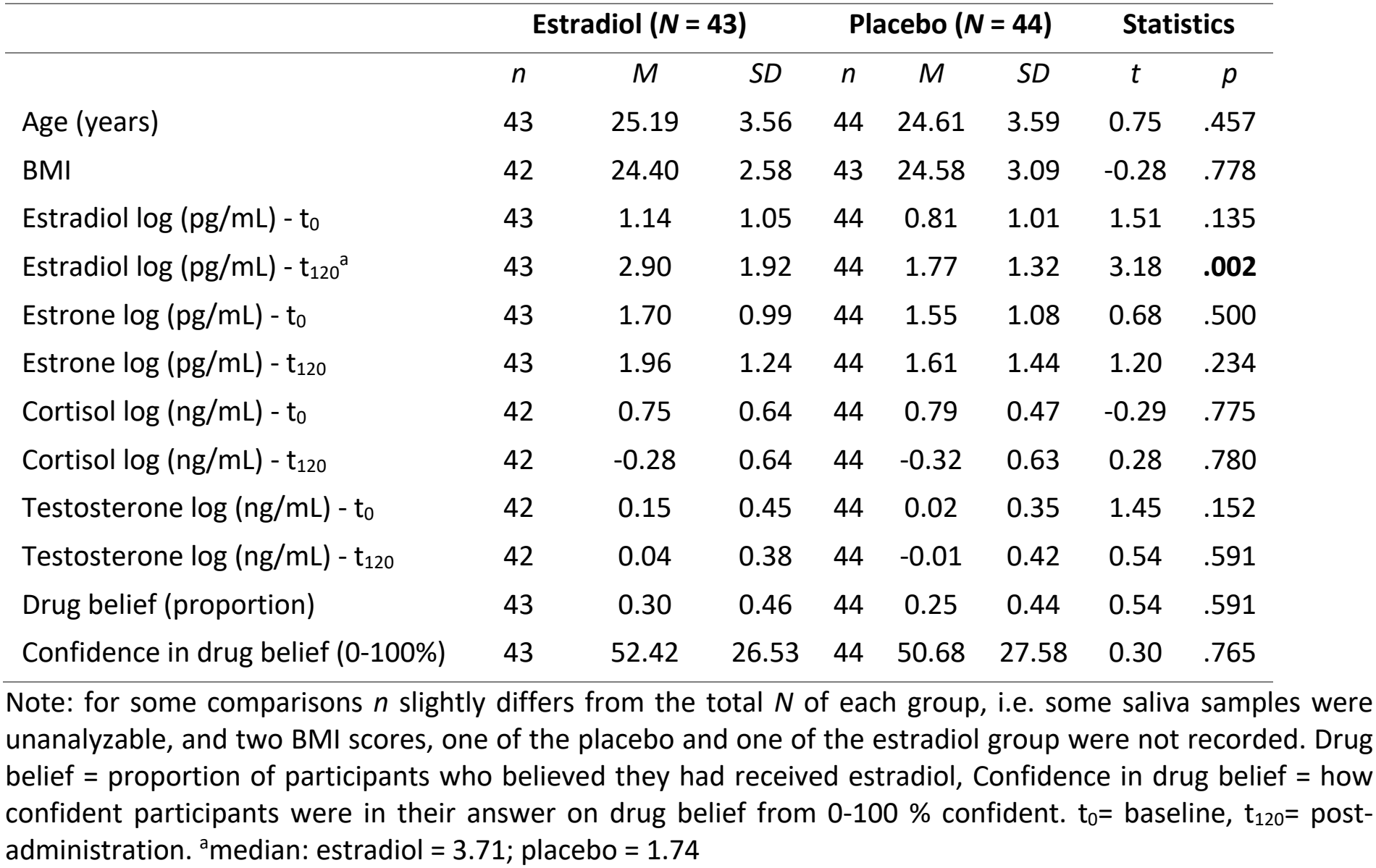
Descriptives by drug treatment (Estradiol vs. Placebo)

|  | **Estradiol (*N* = 43)** |  |  | **Placebo (*N* = 44)** |  |  | **Statistics** |  |
|  | *n* | *M* | *SD* | *n* | *M* | *SD* | *t* | *p* |
|---|---|---|---|---|---|---|---|---|
| Age (years) | 43 | 25.19 | 3.56 | 44 | 24.61 | 3.59 | 0.75 | .457 |
| BMI | 42 | 24.40 | 2.58 | 43 | 24.58 | 3.09 | -0.28 | .778 |
| Estradiol log (pg/mL) - t<sub>0</sub> | 43 | 1.14 | 1.05 | 44 | 0.81 | 1.01 | 1.51 | .135 |
| Estradiol log (pg/mL) - t<sub>120</sub><sup>a</sup> | 43 | 2.90 | 1.92 | 44 | 1.77 | 1.32 | 3.18 | **.002** |
| Estrone log (pg/mL) - t<sub>0</sub> | 43 | 1.70 | 0.99 | 44 | 1.55 | 1.08 | 0.68 | .500 |
| Estrone log (pg/mL) - t<sub>120</sub> | 43 | 1.96 | 1.24 | 44 | 1.61 | 1.44 | 1.20 | .234 |
| Cortisol log (ng/mL) - t<sub>0</sub> | 42 | 0.75 | 0.64 | 44 | 0.79 | 0.47 | -0.29 | .775 |
| Cortisol log (ng/mL) - t<sub>120</sub> | 42 | -0.28 | 0.64 | 44 | -0.32 | 0.63 | 0.28 | .780 |
| Testosterone log (ng/mL) - t<sub>0</sub> | 42 | 0.15 | 0.45 | 44 | 0.02 | 0.35 | 1.45 | .152 |
| Testosterone log (ng/mL) - t<sub>120</sub> | 42 | 0.04 | 0.38 | 44 | -0.01 | 0.42 | 0.54 | .591 |
| Drug belief (proportion) | 43 | 0.30 | 0.46 | 44 | 0.25 | 0.44 | 0.54 | .591 |
| Confidence in drug belief (0-100%) | 43 | 52.42 | 26.53 | 44 | 50.68 | 27.58 | 0.30 | .765 |

Note: for some comparisons *n* slightly differs from the total *N* of each group, i.e. some saliva samples were unanalyzable, and two BMI scores, one of the placebo and one of the estradiol group were not recorded. Drug belief = proportion of participants who believed they had received estradiol, Confidence in drug belief = how confident participants were in their answer on drug belief from 0-100 % confident. t<sub>0</sub>= baseline, t<sub>120</sub>= post-administration. <sup>a</sup>median: estradiol = 3.71; placebo = 1.74

### Task procedure

Participants sat in the same room, separated in individual cubicles. At 2:30 p.m., participants performed the risk paradigm, which lasted approximately 20 min. The paradigm consisted of two separate risk tasks, in fixed order. First, participants performed a loss aversion task (Figure 1A), and second, a double-or-nothing task (Figure 1B). Prior to both tasks, participants read instructions, filled out control questions, and played a few practice trials to ensure they completely understood the instructions. In both tasks, no immediate feedback was given to avoid carry-over effects of the outcome to the next trial. Participants were informed that at the end of the experiment, one trial of each task was randomly selected and paid out according to the participant’s decision in that trial during the experiment. Any net amount from the initial endowment was theirs to keep, and similarly any eventual gain earned in the experiment was added on top of their initial € 10 endowment. This is a standard procedure used in behavioral economics (De Martino et al., 2010; Tom et al., 2007), established to ensure that participants evaluate each gamble independently, and that there are no learning or interaction effects across trials.

**Figure 1.**
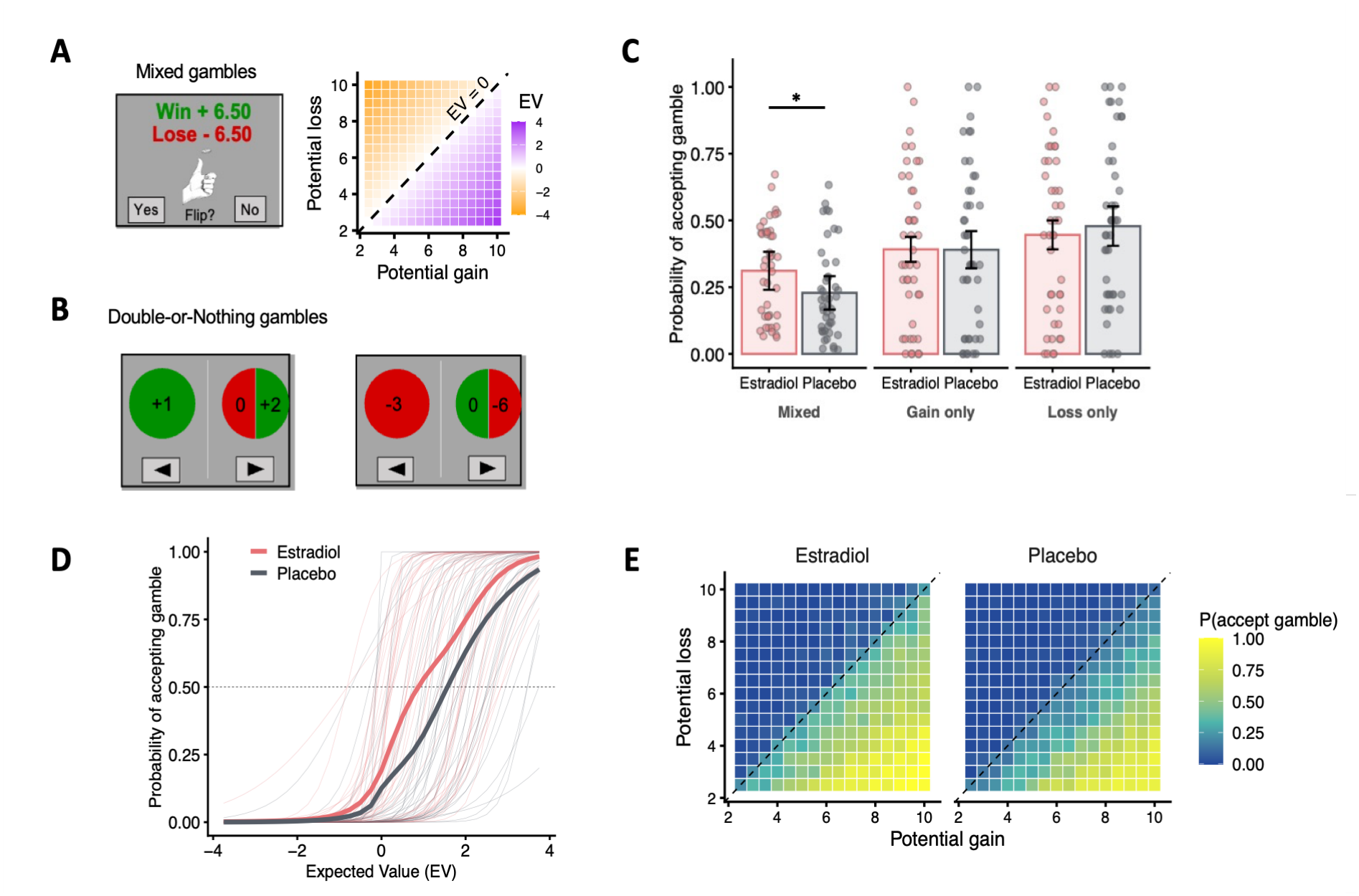
Estradiol selectively increases risk-taking for mixed gain-loss gambles. **A)** Left: example mixed gamble trial. Participants decided whether to accept or reject a 50-50 gamble involving a potential gain and loss. Accepting the gamble resulted in a coin flip determining the outcome; rejecting the gamble resulted in no gain or loss; right: Gain-loss matrix (±€ 2.5 to ±€ 10) from which a gamble was randomly sampled on each trial. Cell color indicates the gamble’s expected value (EV), the dashed line indicates gain-loss combinations with an EV of 0. **B**) Example gain-only and loss-only double-or-nothing trials. Participants chose between a certain outcome and a 50-50 gamble yielding either double the amount or zero. No immediate feedback was provided in all mixed and double-or-nothing trials. **C**) Mean proportion of accepted gambles for mixed, gain-only, and loss-only gambles in the estradiol (red) and placebo (grey) groups. Bars indicate group means, error bars indicate 95% confidence intervals, and dots show individual participant means. The figure illustrates a significant effect of estradiol on risk-taking for mixed gambles, but no effects on risk-taking for gain-only and loss-only gambles. Asterisks indicate significant group differences (* *p* < .05). **D**) Acceptance probability for mixed gambles as a function of expected value (EV) Thin lines represent participant-specific logistic fits for participants receiving estradiol (red) or placebo (grey). Thick lines represent the corresponding group-average logistic fits. The dashed horizontal line denotes the indifference point corresponding to a 50% probability of accepting a gamble. **E**) Heatmaps showing the probability of accepting mixed gambles across the gain-loss matrix for the estradiol and placebo groups. Colors indicate the observed probability of accepting each gain-loss combination. The dashed diagonal denotes gambles with an expected value (EV) of 0.

### Drug administration

We randomly assigned participants in a double-blind procedure to receive a single dose of 2 mg estradiol (Divigel®, *n* = 43) or placebo gel (*n* = 44), carefully matched in texture, consistency and smell. The gel was topically applied by the participant to the chest, shoulders, and upper arms while wearing gloves to prevent contamination. The application was checked afterwards by a male research assistant. The pharmacokinetics of this dosage and administration technique have previously been established in men (Eisenegger et al., 2013), demonstrating that estradiol levels peak 2 h post-administration and remain elevated for at least 7 h. Behavioral testing commenced 2 h post-administration, with the risk task administered 4 h post-administration.

### Risk task

To assess risk-taking for options with gain and loss outcomes, and examine whether estradiol affects risk-taking by influencing loss aversion, we used an adapted version of an established risk task involving mixed gain-loss gambles by (De Martino et al., 2010). On each trial, participants decided whether to accept or reject a gamble with an equal (50%) probability of winning or losing a variable amount of money, determined by a fair coin flip (henceforth “mixed gamble”, Figure 1A). If participants rejected the mixed gamble they neither gained nor lost money. The gain and loss amounts ranged from ± € 2.5 to ± € 10, in steps of € 0.5, resulting in a symmetric gain-loss matrix with 256 unique gambles, from which one gamble was randomly sampled on each trial (Figure 1A).

To distinguish between effects on loss aversion and more general effects on risk preferences, we included a separate series of gain-only and loss-only “double-or-nothing” gambles, consistent with previous research on loss aversion (De Martino et al., 2010; Rutledge et al., 2015; Figure 1B). Whereas the mixed gambles contained both a potential gain and a potential loss, the double-or-nothing gambles isolated risk-taking in the gain and loss domains separately. The “double-or-nothing” gambles consisted of 21 trials involving only gains (with no possible loss), and 21 trials involving only losses (with no possible gain), presented in intermixed order. On each trial, participants chose between accepting a certain monetary outcome (i.e., gain or loss) and a 50-50 gamble that yielded either double the certain amount or € 0. Seven gain and seven loss values (€ 1, 2.5, 4, 5.5, 7, 8.5, 10) were presented three times in random order. Due to a programming error, six trials with a sure gain or loss of € 7 were excluded from analysis because the gamble offered € 15 instead of the intended € 14, resulting in unequal expected values between the choice options.

### Hormonal assays

To assess hormonal concentrations and check whether our manipulation was successful, we collected saliva samples via passive drool into a 2 mL polypropylene vial and stored at -30 degrees Celsius. Saliva samples were analyzed for estradiol and estrone with gas chromatography tandem mass spectrometry (GCMS/MS), including testosterone and cortisol with liquid chromatography tandem mass spectrometry (LCMS/MS) (see Supplement Information for further details). Estrone was included in the assay to check for potential contamination of the drug application. Testosterone and cortisol were assessed to test for potential baseline differences and ensure that behavioral differences were explained by elevated estradiol levels rather than other hormones. Saliva values were winsorized based on three median absolute deviations from the median and log-transformed. Table 1 shows that baseline hormone concentrations (t_0_) did not differ between groups, while two hours after administration (t_120_) estradiol concentration was significantly increased in the estradiol compared to placebo group (but not estrone, testosterone and cortisol concentrations), confirming our manipulation was successful.

### Genotyping

DNA was collected using sterile cotton buccal swabs (Sarstedt AG, Germany), and purified applying the QIAamp DNA Mini kit (Qiagen, Germany). Repeat length polymorphisms such as DAT1 VNTR polymorphism were investigated by multiplex PCR with fluorescent-dye-labeled primers and capillary electrophoresis. The single base primer extension (SBE) method also known as minisequencing was applied for the typing of single nucleotide polymorphism (SNP) variants (Val158Met) in the COMT gene (see Supplement Information for details).

### Statistical analysis

#### Behavioral analysis: Probability of risk-taking

To assess whether estradiol administration influenced risk preferences for mixed gambles, we compared the mean proportion of accepted gambles between drug groups (estradiol vs. placebo) using Welch’s independent-samples t-tests. For the double-or-nothing task, acceptance rates were analyzed using a mixed ANOVA with drug group (Estradiol, Placebo) as a between-subject factor and valence (Gain, Loss) as a within-subject factor. We also estimated the expected value at which participants were indifferent between choosing or rejecting a mixed gamble (i.e. at 0.5 probability, also known as risk premium point (e.g. De Martino et al., 2010), by fitting a logistic regression to each participant’s mixed-gamble choice data and subsequently comparing groups using Welch’s independent-samples t-tests. Effect sizes are reported as generalized eta squared (ηG^2^) for ANOVAs and Cohen’s d for t-tests. For all analyses, Bayes factors are reported. Bayes factors are expressed as BF_10_ and BF_01_ to quantify evidence for the alternative and null hypotheses, respectively. All analysis were done using R statistical software package (version 4.6.2, R Development Core Team).

#### Hierarchical Bayesian Modeling

To assess the extent to which trial-by-trial choice behavior was explained by loss aversion, or other processes involved in risky decision-making (i.e. risk attitude or choice stochasticity), we fitted a Prospect Theory-derived model (Kahneman & Tversky, 1979; Tversky & Kahneman, 1992) using a hierarchical Bayesian approach implemented in the package hBayesDM (Ahn et al., 2017; Zhang et al., 2020). Applying such a computational model helps to understand the latent parameters (loss aversion, stochasticity, risk aversion) that contribute to the valuation of mixed gambles on a trial-by-trial basis and allows for better comparison with the broader literature on loss aversion (Chumbley et al., 2014; De Martino et al., 2010; Sokol-Hessner et al., 2015, 2016). We chose a hierarchical Bayesian approach because it allows simultaneous estimation of the participant-level (i.e. level one, each choice) and group-level parameters (i.e. level two, population mean). This ensures that both inter- and intra-individual variability are incorporated in the model, yielding more stable parameter estimates and reduces sensitivity to noise and extreme individual outliers.

For the mixed gambles, we modelled the utility (U) for gains and for losses with equations (1) and (2), respectively. These subjective utilities were then used to estimate the probability of accepting the gamble with a softmax function (3).

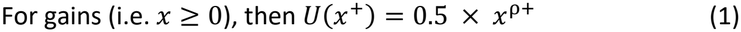

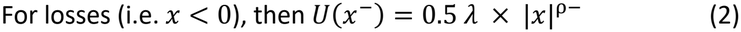

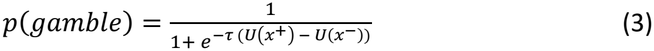

The parameter rho (ρ) indicates the curvature of the utility function (Figure 2A) and represents the risk attitude and diminishing utility for gains (ρ^+^) and losses (ρ^-^). A ρ = 1 indicates risk neutrality, while a ρ^+^ > 1 indicates risk-seeking and a ρ^+^ < 1 indicates risk aversion for gains, with the opposite for losses (ρ^-^). The parameter lambda (λ) quantifies the degree of loss aversion, such that a lambda of 1 indicates that gains and losses of the same amount are weighted equally (i.e. gain-loss neutrality), while a λ > 1 indicates that losses are weighted more than equivalent gains (i.e. loss aversion), and a λ < 1 indicates that losses are weighted less than equivalent gains (i.e. gain seeking). The parameter *τ* assesses the internal consistency in choice behavior, in other words, participants with a high *τ* value show greater consistency across choices, whereas participants with a low *τ* show greater inconsistency or decision noise. For completeness, we tested an alternative model where only one rho was estimated, which was equal for gains and losses.

**Figure 2.**
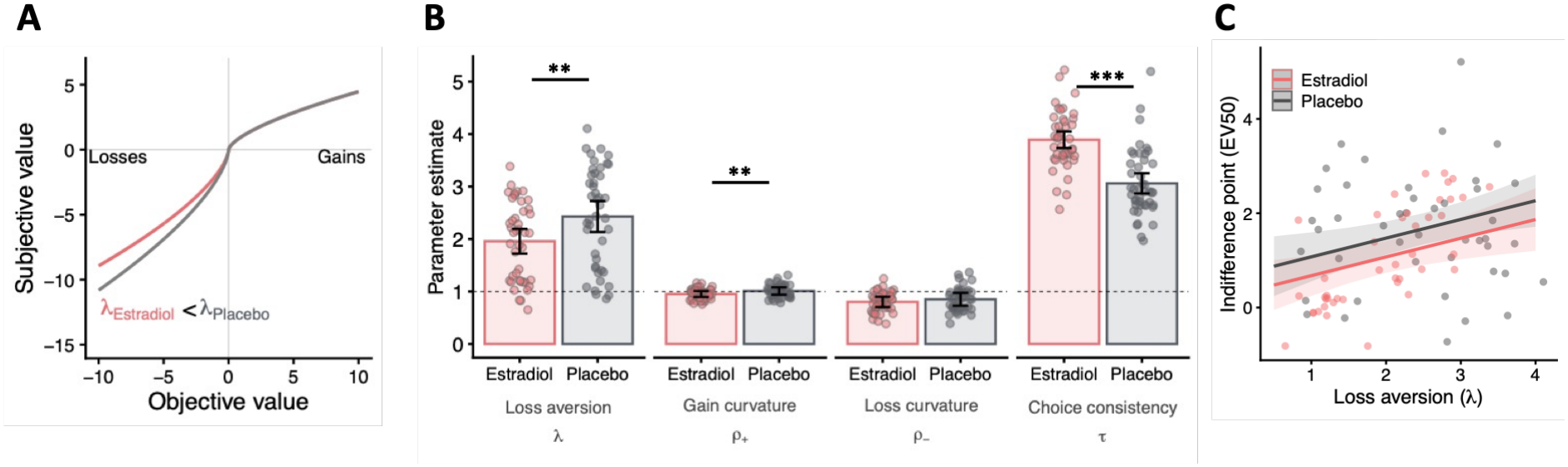
Prospect Theory-based computational modeling reveals estradiol reduced loss aversion. **A**) Hypothesized effect of estradiol on the Prospect Theory value function through reduced loss aversion (λ). The value function for estradiol (red) shows lower loss aversion than placebo (gray), resulting in reduced weighting of losses relative to gains while holding value sensitivity (curvature, ρ) constant across conditions. An alternative hypothesis is that estradiol increases risk-taking by enhancing sensitivity to rewards, which would be reflected in reduced concavity of the gain-side value function (ρ). The computational analyses primarily supported the loss-aversion account. **B**) Parameter estimates derived from the hierarchical Bayesian model. Estimated parameters include loss aversion (λ), gain and loss curvature (ρ+ and ρ−), and choice consistency (τ). Dots represent individual participants’ mean estimates; bars indicate group means ± 95% confidence intervals. The dashed horizontal line indicates the reference value of 1, corresponding to risk-neutral valuation for ρ+ and ρ−. Most participants exhibited loss aversion (λ > 1). Asterisks indicate a significant difference (** *p* < .01, *** *p* < .001). **C**) Relationship between model-derived loss aversion (λ) and behavioral indifference points (EV50). Higher loss-aversion estimates were associated with higher EV50 values, indicating that participants with stronger loss aversion required gambles with more favorable expected values before reaching indifference between accepting and rejecting a gamble. This association links the computational estimate of loss aversion (λ) to the behavioral measure of loss aversion derived from the gambling task. Dots represent individual participants, colored by treatment group. Lines show group-specific regression fits; shaded regions indicate 95% confidence intervals.

For the double-or-nothing gambles, we used the same model-based approach to estimate the utility curvature (ρ), providing a measure of general risk attitude in the gain and loss domains (for full model specification see Supplement Information). This analysis allowed us to determine whether estradiol effects were specific to loss aversion or reflected broader changes in risk attitudes.

Group differences for each parameter were examined using Welch’s independent-samples t-tests with associated effect sizes (Cohen’s d).

## Results

We first examined behavioral effects of estradiol on gamble acceptance and then used Prospect Theory-based computational modelling to characterize the underlying decision processes.

### Exogenous estradiol increases acceptance of mixed gambles

Participants administered with estradiol accepted more mixed gambles than participants receiving placebo (*M*_Estradiol_ = 0.31, *SD* = 0.18; *M*_Placebo_ = 0.23, *SD* = 0.17; *t*(84.59) = 2.24, *p* = .028, 95% CI [0.01, 0.16], *d* = 0.48, BF_10_ = 1.96; Figure 1C). This behavioral shift was reflected by a significantly lower expected value (EV) at which the estradiol group was indifferent between accepting and rejecting a gamble compared with the placebo group (EV50, defined as the EV corresponding to a 50% acceptance rate; *M*_Estradiol_ = 1.06, *SD* = 1.06; *M*_Placebo_ = 1.64, *SD* = 1.23; *t*(83.69) = -2.39, *p* = .019, 95% CI [-1.07, -0.10], *d* = -0.51, BF_10_ = 2.59, Figure 1D).

We next examined acceptance of the gain-only and loss-only double-or-nothing gambles (Figure 1B) to assess whether the observed estradiol effects reflected broader changes in risk-taking rather than effects specific to mixed gain-loss decisions. Estradiol administration compared to placebo did not differentially alter overall risk aversion for these double-or-nothing gambles (*F*(1,85) = 0.08, *p* = .785, η^2^G < .001, BF_01_ = 3.45). This lack of effect did not depend on the domain of the gambles, as the interaction between treatment (estradiol vs. placebo) and domain (gain vs. loss) was non-significant (*F*(1,85) = 0.32, *p* = .573, η^2^G < .001, BF_01_ = 3.87; gain-only: *M*_Estradiol_ = 0.39, *SD* = 0.28, *M*_Placebo_ = 0.39, *SD* = 0.30; loss-only: *M*_Estradiol_ = 0.45, *SD* = 0.31, *M*_Placebo_ = 0.48, *SD* = 0.31; Figure 1B). Independent of treatment, participants accepted more loss-only gambles than gain-only gambles (*M*_Loss_ = 0.46, *SD* = 0.31, *M*_Gain_ = 0.39, *SD* = 0.29; *F*(1,85) = 5.59, *p* = .020, η^2^G = .014, BF_10_ = 2.08). In sum, estradiol administration increased risk-taking for mixed gain-loss gambles, such that participants were willing to accept gambles at lower expected values, while having no significant effect on risk-taking for gambles involving only gains or only losses.

### Hierarchical computational modeling: primary modulation of loss aversion

To determine whether the observed increase in mixed-gamble acceptance was explained by changes in loss aversion or risk attitude (i.e., utility curvature; Figure 2A), we applied a Prospect Theory-inspired computational model that separately estimated these components. To allow for differences in sensitivity for gains and losses, we compared two models that computed the choice utility (U) of each gamble (*x*): one with a single curvature parameter (ρ) for both gains and losses, and one with separate curvature parameters for gains and for losses (ρ+ and ρ-, see Equation 1-2). One additional parameter lambda (λ) quantified the degree of loss aversion in loss gambles.

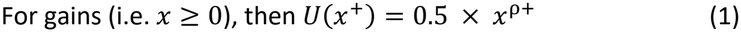

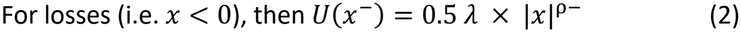

Model comparison showed that the two-curvature model provided a better fit to the data (Δ Leave-One-Out Information Criterion, ΔLOOIC: estradiol = 258, placebo = 208; Table S1), and that it provided a good fit to observed mixed gamble choice data (posterior predictive check; Figure S2). Results from this model were used for all subsequent analyses.

Computational modelling indicated that the behavioral increase in mixed-gamble acceptance was primarily associated with a reduction in loss aversion rather than shifts in risk attitude. Estradiol significantly reduced loss aversion (λ) relative to placebo (*M*_Estradiol_ = 1.96, *SD* = 0.74; *M*_Placebo_ = 2.43, *SD* = 0.94; *t*(81.24) = -2.60, *p* = .011, 95% CI [-0.83, -0.11], *d* = -0.56, BF_10_ = 3.97; Figure 2B). Consistent with the behavioral findings, higher loss-aversion estimates were associated with higher indifference points (EV50; β = 0.40, *SE* = 0.14, *t*(84) = 2.82, *p* = .006; Figure 2C), indicating that participants with greater loss aversion required gambles with higher expected values before reaching indifference between accepting and rejecting a gamble.

Estradiol also increased choice consistency (τ) (*M*_Estradiol_ = 3.89, *SD* = 0.56; *M*_Placebo_ = 3.06, *SD* = 0.64; *t*(83.71) = 6.44, *p* <.001, 95% CI [0.57, 1.09], *d* = 1.38, BF_10_ = 1.35 × 10^6^). Estradiol altered the curvature of the gain value function (ρ+), though the difference was small and both groups’ values were close to 1, indicating near risk-neutral valuation of gains (*M*_Estradiol_ = 0.95, *SD* = 0.10; *M*_Placebo_ = 1.01, *SD* = 0.12; *t*(83.46) = -2.46, *p* = .016, 95% CI [-0.10, -0.01], *d* = -0.53, BF_10_ = 2.99). For the loss curvature parameter (ρ−), both drug groups displayed risk seeking for losses (rho values < 1), with no significant difference between groups (*M*_Estradiol_ = 0.80, *SD* = 0.19; *M*_Placebo_ = 0.85, *SD* = 0.22; *t*(83.67) = -1.13, *p* = .261, 95% CI [-0.14, 0.04], *d* = -0.24, BF_01_ = 2.56).

A similar computational model of the double-or-nothing gambles (equation 4, Methods) revealed a difference between drug groups for the risk curvature parameter for gain-only gambles (*M*_Estradiol_ = 0.43, *SD* = 0.34; *M*_Placebo_ = 0.60, *SD* = 0.34; *t*(84.99) = -2.29, *p* = .025, 95% CI [-0.31, -0.02], *d* = -0.49, BF_10_ = 2.14). Further inspection suggested that this difference was driven primarily by the smallest gain values (i.e. € 1 sure option; Figure S5), whereas differences for larger gain amounts were minimal or not present. This pattern suggests that the lower gain-curvature estimates in the estradiol group were largely attributable to behavior in low-value gain trials. No group difference was observed for the loss-only gambles (*M*_Estradiol_ = 0.86, *SD* = 0.57; *M*_Placebo_ = 0.94, *SD* = 0.48; *t*(81.92) = -0.72, *p* = .474, 95% CI [-0.31, 0.14], *d* = -0.15, BF_01_ = 3.55).

As a robustness check, we fitted an alternative Prospect Theory model in which mixed, gain-only, and loss-only gambles were analyzed jointly. Consistent with the primary analyses, estradiol reduced loss aversion (*p* = .024, 95% CI [-0.47, -0.03]), with no statistical differences for gain curvature, loss curvature, or choice consistency (see Supplemental Information). These findings indicate that the effect of estradiol on loss aversion was robust across model specifications.

### Exploratory analysis: individual variation in baseline dopamine indexed by genetic polymorphisms

Because previous work has suggested that estradiol’s effects on cognition may depend on baseline dopamine function, we examined whether polymorphisms associated with striatal dopamine signaling (DAT) and prefrontal dopamine signaling (COMT) moderated estradiol’s effects on risky decision-making. Neither DAT nor COMT genotype moderated the effect of estradiol on loss aversion or any other model parameter (all interaction *p*s > .05; see Supplemental Information). Exploratory analyses revealed a main effect of COMT genotype on the gain curvature parameter (ρ+), independent of drug condition (*F*(2,81) = 3.81, *p* = .026). Specifically, Val/Val carriers exhibited lower gain curvature (ρ+) values than Met/Met carriers (*M*_Val/Val_ = 0.94, *SD* = 0.07; *M*_Met/Met_ = 1.03, *SD* = 0.10; *t*(81) = 2.54, *p* = .035, *d* = 0.84). No other pairwise differences between COMT genotype groups were statistically significant. Importantly, the effect of estradiol on loss aversion remained significant after accounting for DAT and COMT genotype (see Supplemental Information).

## Discussion

Loss aversion is a central component of risky decision-making that contributes to how individuals evaluate potential gains and losses during choice. Much research has been devoted to understanding the psychological and neural mechanisms underlying loss aversion, yet relatively little is known about how biological factors shape this phenomenon and contribute to individual differences in risky choices. Estradiol is a candidate biological modulator implicated in reward processing and decision-making. Using a randomized placebo-controlled administration design, we establish causal evidence that estradiol increases acceptance of mixed gambles but not of gambles in which only gains or only losses were possible. Computational modelling further suggests that these behavioral differences were primarily driven by reduced loss aversion rather than changes in general risk preferences. In contrast, effects on more general measures of risk sensitivity were inconsistent across models and generally small or absent. Together, these findings suggest that estradiol influences risky choice by altering how potential gains and losses are weighted rather than by broadly increasing risk-taking.

Typically, people dislike losses, valuing them approximately two to three times more strongly than equivalent gains (Kahneman & Tversky, 1979; Sokol-Hessner & Rutledge, 2019). Although estradiol significantly reduced loss aversion, participants in both treatment conditions remained loss averse, with λ estimates above 1 and within the typical range reported in the literature.

Correlational studies in cycling women have linked the (pre-)ovulatory phase and higher estradiol levels to a reduced preference for immediate rewards (Smith et al., 2014), reduced learning from negative outcomes (Diekhof & Ratnayake, 2016), and increased acceptance of mixed gambles and reduced loss aversion, but not changes in risk aversion for gains (Lazzaro et al., 2016). High endogenous estradiol levels have also been linked to increased mesolimbic activity in response to rewards (Caldu & Dreher, 2007; Diekhof & Ratnayake, 2016; Dreher et al., 2007) and reduced ventral striatal activity when anticipating losses (Bayer et al., 2013). We extend this literature by showing a causal effect of estradiol on risky choice. Specifically, estradiol reduced men’s sensitivity to losses relative to gains (loss aversion), whereas evidence for changes in general risk sensitivity or choice consistency was less robust across model specifications (see also Zethraeus et al., 2009). Moreover, the increase in risk-taking under estradiol reflected a lower indifference point (EV50) rather than EV-insensitive risk-taking: acceptance of negative-EV gambles remained low in both groups (Figure 1D).

How might estradiol influence loss aversion? Prior work in animals and humans suggests that estradiol modulates decision-making through interactions with the dopamine system (Becker, 1999; Diekhof, 2018). Estradiol has been shown to enhance dopaminergic signaling in mesolimbic circuits (Czoty et al., 2009; Calipari et al., 2017; Becker, 1990; Lévesque & Di Paolo, 1988; Pasqualini et al., 1995; Yoest et al., 2018) and may affect sensitivity to rewards and losses through D1- and D2-mediated signaling pathways (Clark & Dagher, 2014; Diekhof, 2018). Consistent with this proposed estradiol-dopamine interaction, fluctuations in endogenous estradiol and experimentally induced increases in estradiol have been associated with altered reward-related neural activity (Bayer et al., 2020; Diekhof & Ratnayake, 2016; Dreher et al., 2007; Thomas et al., 2014). Our findings suggest that estradiol influences the relative weighting of potential gains and losses, potentially through interactions with dopaminergic systems involved in valuation and reward processing. To explore whether individual differences in dopamine function moderated these effects, we examined dopamine-related polymorphisms associated with striatal (DAT) and prefrontal (COMT) dopamine capacity. We found no evidence that either genotype moderated the effects of estradiol on risk-taking or loss aversion. However, these exploratory analyses were underpowered to detect small genetic effects given the small sample sizes within genotype groups and should therefore be interpreted cautiously and replicated in larger samples. Nevertheless, the effect of estradiol on loss aversion remained robust after accounting for DAT and COMT genotype. Future studies combining estradiol administration with neuroimaging or other direct measures of dopamine function will be required to directly test the role of dopamine in estradiol-induced changes in loss aversion.

Our findings also provide new insight into neurobiological accounts of loss aversion (Sokol-Hessner & Rutledge, 2019). This framework proposes that neuromodulatory systems such as dopamine and norepinephrine contribute to risky decision-making by modulating the valuation of gains and losses. Within this framework, the present findings suggest estradiol may represent an additional biological modulator of the valuation processes underlying loss aversion. Further work will be required to determine how estradiol interacts with dopaminergic and noradrenergic systems implicated in loss aversion.

Although, estradiol also increased choice consistency and a modestly reduced gain-curvature (ρ+) in the mixed-gamble model, unlike the effect on loss aversion, these effects were not robust across model specifications. Thus, estradiol appears to primarily affect the weighting of losses relative to gains rather than general risk sensitivity.

To provide a more controlled test of the effects of estradiol, we recruited only men, as they generally have stable, low baseline estradiol levels and lack interference from co-fluctuating hormones like progesterone. While drug challenge paradigms often induce supraphysiological hormone levels, transdermal estradiol administration (2 mg) produces moderate increases, comparable to luteal-phase levels in naturally cycling women and slightly above the normal range for males (Eisenegger et al., 2013). Whether the present findings generalize to women or to chronic hormonal treatments remains to be investigated. Unlike acute estradiol administration, chronic oral contraceptive use alters multiple hormonal systems and suppresses endogenous hormonal fluctuations, which may contribute to the largely null effects on value-based decision-making reported in oral contraceptive users (Lewis et al., 2022). Correlational studies in naturally cycling women have linked higher estradiol levels to reduced loss aversion (Lazzaro et al., 2016). Future studies experimentally manipulating estradiol levels in women, while directly comparing acute hormonal manipulations, natural hormonal fluctuations, and chronic hormonal treatments, will be required to determine the generalizability of the present findings and dissociate the effects of estradiol from those of co-fluctuating hormones such as progesterone.

Taken together, our findings extend previous correlational evidence on the role of estradiol in human value-based decision-making by providing causal evidence that a single dose of estradiol influences risky choice in men and, importantly, that it does so primarily by reducing loss aversion. These findings extend current neurobiological models of loss aversion and highlight a role for steroid hormones in the computational processes underlying human risky decision-making. Given the importance of loss aversion in a variety of domains in daily decision-making, such as in finance, health, and public policy, as well as the widespread use of estradiol-containing hormonal contraceptives, these effects warrant further investigation.

## Acknowledgements

We thank Christina Fasching, Lisa Rosenberger and Nace Mikus for assistance with data collection; Miriam Ernhoefer-Reßler and Bernhard Wagner for salivary assays; Romana Raab for genotyping; Igor Riecansky for medical support; Rupert Lanzenberger for medical ethics support; Michael Naef for feedback during conceptualization. The study was supported by the Vienna Science and Technology Fund (WWTF VRG13-007).

## Research Transparency Statement

### Preregistration

The study was not preregistered. Data were collected in 2017, and analyses were conducted after data collection. The primary analyses tested hypotheses formulated prior to data collection. Exploratory analyses are explicitly identified as such in the manuscript.

### Open Science

All data, analysis code, and materials are available upon reasonable request and will be made publicly available upon acceptance of the manuscript for publication.

