## Supplement Information for "Estradiol causally reduces loss aversion in human risky decision-making"

(*) corresponding author: a.b.losecaat.vermeer@fsw.leidenuniv.nl

### *Model comparison and fit*

**Table S1. Model comparison for loss aversion**

| **Model** | **Estradiol** | | **Placebo** | |
|---|---|---|---|---|
| | *LOOIC* | *weight* | *LOOIC* | *weight* |
| **1 $\rho$** | 4258 | 0.057 | 3650 | 0.074 |
| **2 $\rho$** | 4000 | 0.943 | 3442 | 0.926 |

*Note.* $\rho$ = curvature parameter. Leave-One-Out Information Criterion (LOOIC). Lower LOOIC indicates better model fit.

### *Posterior predictive check*

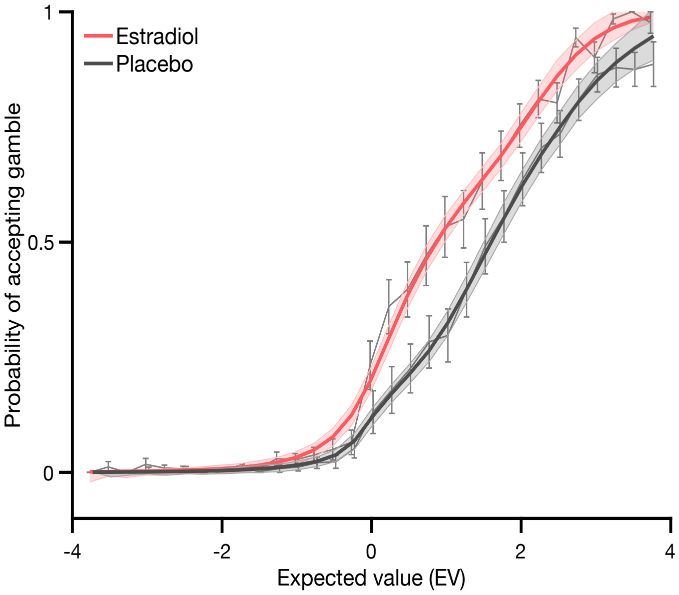


**Figure S1. Hierarchical computational model fit.** Mean observed acceptance probabilities for mixed gambles as a function of expected value (thin grey line) overlaid with the model-predicted acceptance probabilities for the estradiol (red) and placebo (dark gray) groups. Error bars and ribbons indicate ± SEM. The close overlap between observed and predicted probabilities indicate that the model provided a good fit to the behavioral data. Mean predictive accuracy for the mixed gamble task was 89.61 +/- 5.57 % for the estradiol group, and 91.32 +/- 4.43 % for the placebo group.

#### ***Double-or-nothing gambles***

For the double-or-nothing gambles, we used the same model-based approach described in the manuscript to estimate the utility curvature ($\rho$). As in the main analysis, utility (U) was modelled separately for gains and for losses using the equations below. The subjective utilities were then incorporated into a softmax choice function to estimate the probability of accepting each gamble.

Model: Gain-only

$$U(\text{safe}) = x^{\rho}$$

$$U(\text{gamble}) = 0.5 \times x^{\rho}$$

$$p(gamble) = \frac{1}{1 + e^{-\tau\,(U(\text{gamble}) - U(\text{safe}))}}$$

Model: Loss-only

$$U(\text{safe}) = -\lambda \times |x|^{\rho}$$

$$U(\text{gamble}) = -0.5 \times \lambda \times |x|^{\rho}$$

$$p(gamble) = \frac{1}{1 + e^{-\tau\,(U(\text{gamble}) - U(\text{safe}))}}$$

#### ***Double-or-nothing Gain-only gambles: Risk curvature***

A computational model for the double-or-nothing gambles revealed a difference between drug groups for the risk curvature parameter for gain-only gambles ($M_{\text{Estradiol}} = 0.43$, $SD = 0.34$; $M_{\text{Placebo}} = 0.60$, $SD = 0.34$; $t(84.99) = -2.29$, $p = .025$, 95% CI [-0.31, -0.02], $d = -0.49$, $\text{BF}_{10} = 2.14$). Further inspection suggested that this difference was primarily driven by the smallest gain values (e.g., the € 1 sure option vs € 2 gamble; Figure S2). For larger gain amounts (e.g., the € 10 sure option vs € 20 gamble), the expected values of the sure and gamble options were nearly identical across the observed range of $\rho$ values. These observations suggest that the lower $\rho$ parameter in the estradiol group may have been driven largely by increased preference for the sure option in low-value gain trials.

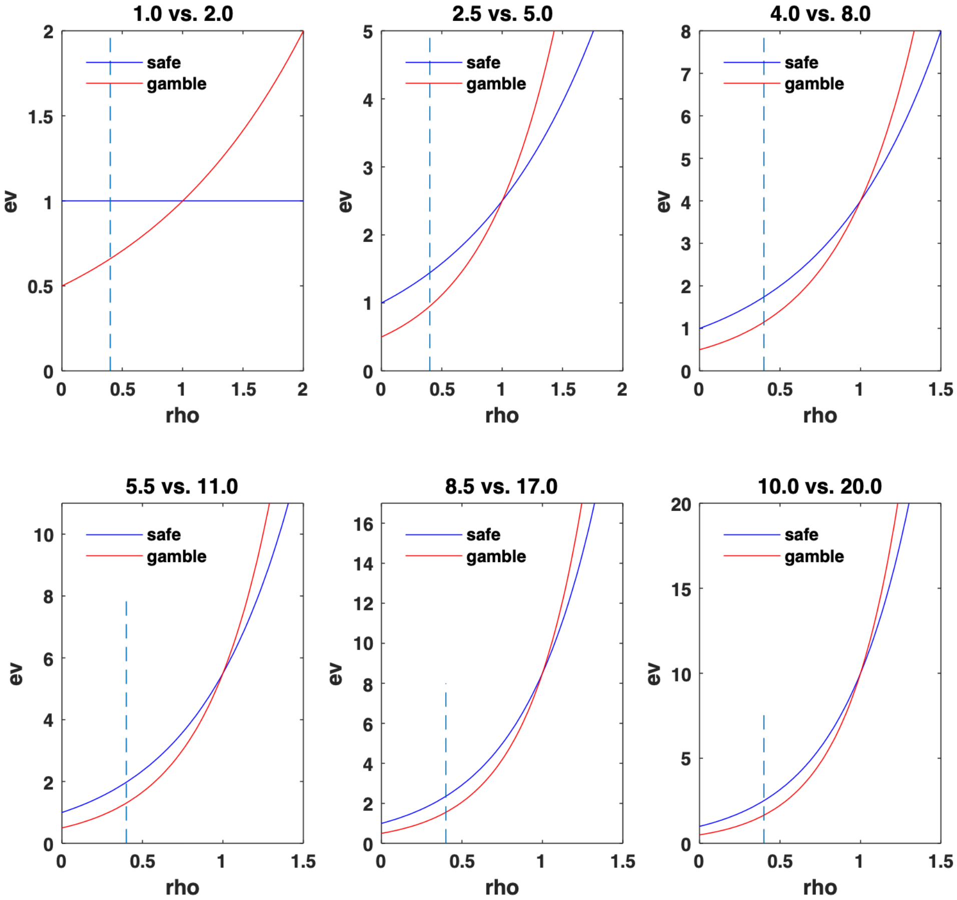


**Figure S2. Expected value functions for gain-only double-or-nothing gambles across different sure-option amounts.** The dashed vertical line indicates the mean gain curvature ($\rho$) value observed in the estradiol group. The blue curve represents the subjective value of the sure option and the red curve the subjective value of the gamble option. The gain-only gambles contained six sure-option amounts (€1, €2.5, €4, €5.5, €8.5, and €10). As shown, differences in expected value (EV) between the sure and gamble options associated with lower rho ($\rho$) values were most pronounced for the smallest sure option (€1), whereas expected-value differences were minimal for larger sure-option amounts. This pattern suggests that the observed group difference in gain curvature was driven primarily by low-value gain trials. Note that y-axis ranges differ across panels because expected values scale with gamble magnitude.

#### *Joint computational modelling of mixed, gain-only, and loss-only gambles*

We fitted an alternative Prospect Theory model in which mixed, gain-only, and loss-only gambles were analyzed jointly. Consistent with the primary analyses, participants receiving estradiol exhibited reduced loss aversion relative to placebo, with no group differences observed for the remaining decision parameters (Table S2). These findings indicate that the effect of estradiol on loss aversion was robust across model specifications, whereas the effect on gain curvature was less stable.

**Table S2. Prospect Theory parameters estimated from the joint model including mixed, gain-only, and loss-only gambles.**

| Parameter | Statistic | p | 95% CI | Cohen’s d | Bayes Factor |
|---|---|---|---|---|---|
| Loss aversion ($\lambda$) | $t(84.98) = -2.29$ | **.024** | [-0.47, -0.03] | -0.49 | $BF_{10} = 2.16$ |
| Gain curvature ($\rho+$) | $t(70.19) = 1.33$ | .189 | [-0.01, 0.06] | 0.28 | $BF_{01} = 2.08$ |
| Loss curvature ($\rho-$) | $t(84.92) = 0.49$ | .626 | [-0.03, 0.05] | 0.10 | $BF_{01} = 4.02$ |
| Choice consistency ($\tau$) | $t(81.89) = 0.11$ | .915 | [-0.60, 0.67] | 0.02 | $BF_{01} = 4.44$ |

*Note*. Statistics are based on Welch's t-tests.

### ***Individual variation in baseline dopamine: genotypes COMT and DAT***

To explore whether baseline dopamine function moderated estradiol's effects, we separately tested DAT and COMT genotype as moderators of drug effects on loss aversion, utility curvature, and choice consistency.

#### *DAT genotype*

Participants were categorized as DAT 10/10 homozygotes (estradiol $n = 19$, placebo $n = 20$) or 9-repeat allele carriers (9R; including 9/9, 9/10 genotypes; estradiol $n = 23$, placebo $n = 24$). One participant carrying a rare 10/11 genotype and one carrying a 9/11 genotype were excluded from DAT moderation analyses (Table S3).

Linear models revealed no DAT × drug interactions for loss aversion ($\lambda$), gain curvature ($\rho+$), loss curvature ($\rho-$), or choice consistency ($\tau$) (Table S4). Importantly, the main effect of estradiol on loss aversion remained significant after accounting for DAT genotype.

**Table S3. Frequency of DAT and COMT polymorphisms**

| | Placebo ($n=44$) | Estradiol ($n=43$) | Total ($N=87$) |
|---|---|---|---|
| **DAT genotype** | | | |
| 9/9 | 8 | 5 | 13 |
| 9/10 | 16 | 17 | 33 |
| 9/11 | 0 | 1 | 1 |
| 10/10 | 20 | 19 | 39 |
| 10/11 | 0 | 1 | 1 |
| **COMT genotype** | | | |
| Met/Met | 13 | 11 | 24 |
| Met/Val | 25 | 22 | 47 |
| Val/Val | 6 | 10 | 16 |

**Table S4. Effects of drug condition, DAT genotype, and their interaction on Prospect Theory parameters.**

| Outcome | Effect | Statistic | p |
|---|---|---|---|
| Loss aversion ($\lambda$) | Drug | $F(1, 82) = 7.17$ | **.009** |
| Loss aversion ($\lambda$) | DAT | $F(1, 82) = 0.41$ | .522 |
| Loss aversion ($\lambda$) | Drug x DAT | $F(1, 82) = 0.07$ | .799 |
| Gain curvature ($\rho+$) | Drug | $F(1, 82) = 5.54$ | **.021** |
| Gain curvature ($\rho+$) | DAT | $F(1, 82) = 2.38$ | .127 |
| Gain curvature ($\rho+$) | Drug x DAT | $F(1, 82) = 0.08$ | .772 |
| Loss curvature ($\rho-$) | Drug | $F(1, 82) = 0.82$ | .369 |
| Loss curvature ($\rho-$) | DAT | $F(1, 82) = 0.13$ | .723 |
| Loss curvature ($\rho-$) | Drug x DAT | $F(1, 82) = 0.01$ | .923 |
| Choice consistency ($\tau$) | Drug | $F(1, 82) = 41.29$ | **<.001** |
| Choice consistency ($\tau$) | DAT | $F(1, 82) = 0.82$ | .367 |
| Choice consistency ($\tau$) | Drug x DAT | $F(1, 82) = 0.01$ | .937 |

#### *COMT genotype*

COMT genotype frequencies were similarly distributed across drug groups (Table S3). Linear models revealed no significant COMT × drug interactions for loss aversion ($\lambda$), gain curvature ($\rho+$), loss curvature ($\rho-$), or choice consistency ($\tau$) (Table S5). Importantly, the main effect of estradiol on loss aversion remained significant after accounting for COMT genotype. Exploratory analyses revealed a main effect of COMT genotype on gain curvature ($\rho+$), independent of drug condition, $F(2, 81) = 3.81$, $p = .026$. Specifically, Val/Val carriers exhibited lower $\rho+$ values than Met/Met carriers ($\mathrm{M}_{\text{Val/Val}} = 0.94$, $SD = 0.07$; $M_{\text{Met/Met}} = 1.03$, $SD = 0.10$; $t(81) = 2.54$, $p = .035$, $d = 0.84$). No other pairwise comparisons reached significance.

**Table S5. Effects of drug condition, COMT genotype, and their interaction on Prospect Theory parameters.**

| Outcome | Effect | Statistic | p |
|---|---|---|---|
| Loss aversion ($\lambda$) | Drug | $F(1, 81) = 6.82$ | **.011** |
| Loss aversion ($\lambda$) | COMT | $F(2, 81) = 1.34$ | .268 |
| Loss aversion ($\lambda$) | Drug x COMT | $F(2, 81) = 1.43$ | .246 |
| Gain curvature ($\rho+$) | Drug | $F(1, 81) = 6.41$ | **.013** |
| Gain curvature ($\rho+$) | COMT | $F(2, 81) = 3.81$ | **.026** |
| Gain curvature ($\rho+$) | Drug x COMT | $F(2, 81) = 0.92$ | .401 |
| Loss curvature ($\rho-$) | Drug | $F(1, 81) = 1.30$ | .258 |
| Loss curvature ($\rho-$) | COMT | $F(2, 81) = 2.30$ | .107 |
| Loss curvature ($\rho-$) | Drug x COMT | $F(2, 81) = 0.58$ | .565 |
| Choice consistency ($\tau$) | Drug | $F(1, 81) = 42.22$ | **<.001** |
| Choice consistency ($\tau$) | COMT | $F(2, 81) = 2.66$ | .076 |
| Choice consistency ($\tau$) | Drug x COMT | $F(2, 81) = 0.20$ | .823 |

#### ***Hormonal assays***

Hormonal assays were identical to those described in (Veselic et al., 2021) and are reproduced here for completeness.

Quantification of estrone and estradiol in saliva samples was performed with derivatization using pentafluorobenzoyl chloride (PFBCl) and the addition of the isotopically labeled internal standards estrone-d4 and estradiol-d5. Organic saliva was reacted with 1.0 mL 1% PFBCl and 0.1 mL pyridine at 60°C for 30 min. The derivatization agents were evaporated, the sample was reconstituted with 0.5 mL NaHCO3 and extracted with 1 mL n-hexane. The organic phase was substituted with 0.2 mL dodecane and subjected to optimized GC-MS/MS analysis using an Agilent 7890 GC with Agilent DB-17ht 15 m x 0.25 mm x 0.15 µm capillary column connected to an Agilent 7010 tandem mass spectrometer operated in MRM mode using negative chemical ionization at 150°C with methane as a reaction gas (40%, 2 mL/min). Method validation was performed using ion transition m/z 464 -> 400 as a quantifier for estrone and m/z 660 -> 596 for estradiol, whereas a LLOQ of 1.92 fg o.c. and 1.94 fg was obtained, respectively.

Quantification of hydrocortisone and testosterone in saliva samples was performed using liquid chromatography tandem mass spectrometry (LCMS/MS), with an Agilent 6460 with electrospray ionization in positive mode coupled to a 1290 UHPLC system. Collision energy was optimized for specific MRM transitions of Hydrocortisone (363.2/121.1 m/z; 363.2/91.1 m/z), Testosterone (289.2/109.1; 289.2/97.1 m/z), 2,3,4-13C3-Hydrocortisone (366.2/124 m/z) and 2,3,4-13C3-Testosterone (292.2/100 m/z). Agilent Poroshell 120 EC-C18 was used for chromatographic separation under reversed phase conditions. The internal standard preparation and internal standard mixture was prepared containing 2,3,4-13C3-Hydrocortisone; 2,3,4-13C3-Testosterone, 2,4,16,16,17-d5-17b-Estradiol and concentration of 5ng/mL each. Samples were prepared by adding 100 µl internal standards (5 ng/mL) to 500µl plasma or saliva and the steroids were extracted using 4 mL MTBE. After 10 min. overhead shacking, the samples were centrifuged for 5 min. at 3000 rpm and the top MTBE layer was transferred to a test tube. MTBE was evaporated using a centrivap concentrator at 40°C (Labconco). The residual sample was then re-dissolved in methanol and analysed by LC-MS/MS.

#### ***Genotyping***

Genotyping procedures were identical to those described in (Veselic et al., 2021) and are reproduced here for completeness.

Buccal swab samples were collected using sterile cotton swabs (Sarstedt AG, Germany). DNA was extracted from swabs using the QIAamp DNA Mini kit (Qiagen, Hilden, Germany) and eluted in a final volume of 50 µL of QIAamp buffer AE (Qiagen). Human nuclear DNA was quantified using the Applied Biosystems (AB) 7500 real-time PCR instrument (Thermo Fisher Scientific, Waltham, MA) and the Quantifiler Human Plus quantification Kit (AB) following manufacturer’s recommendations.

#### *Genotyping of repeat length polymorphisms*

Genomic DNA fragments that contain polymorphic repeat sequences were amplified in two separate reactions: i.e., a multiplex PCR (simultaneously targeting Androgen Receptor (AR) (CAG)n, DAT1 VNTR, ERα(TA)n and ERβ(CA)n) and a singleplex PCR (targeting solely AR(GGN)n), respectively.

The multiplex PCR was performed using 5 ng template DNA in a reaction mix (total volume of 25 µL) consisting of 1 x GeneAmp PCR buffer (AB), 0.25 mM each dNTP, 2.5 units AmpliTaq Gold polymerase (AB) and target specific primers (AR(CAG), DAT1, ERα and Erβ; including 5’-fluorescent-dye-labeled forward primers; details provided in Table 1). The following protocol was applied using the Veriti 96-well thermal cycler (AB): 35 cycles at 95 °C for 30 seconds, 55 °C for 1 minute, and 72 °C for 1 minute. Before the first cycle, an initial denaturation (95 °C for 5 minutes) was included, and the last cycle was followed by a final extension step at 72 °C for 45 minutes.

The singleplex PCR was conducted using 5 ng template DNA in a reaction mix (total volume of 20 µL) containing target specific primers (AR(GGN)n, details provided in Table S1)), 0.5 µL Phire Hot Start II DNA polymerase (Thermo Fisher) in 1 x Phire reaction buffer (Thermo Fisher). Amplification was carried out on the Veriti thermal cycler (AB) and included an initial denaturation step at 98 °C for 30 seconds, followed by 33 cycles of 10 seconds at 98 °C, 30 seconds at 60 °C and 30 seconds at 72 °C. The last cycle was followed by a final extension at 72 °C for 10 minutes.

**Table S6. Panel of loci and primer sets used for the typing of repeat length polymorphisms**

| Marker | Location[b] | Primer sequence 5’-3’ [c] | Dye | Orientation | Conc. (nM)[d] |
| --- | --- | --- | --- | --- | --- |
| **AR(GGN)n**[a] | chrX:67546447-67546603(+) | CCTGGCACACTCTCTTCACA | VIC | forward | 625 |
| | | *GTTTCT*GGCCGAGTGTAGCCGTAG | | reverse | |
| **AR(CAG)n** | chrX:67545237-67545434(+) | CGCGAAGTGATCCAGAACC | 6-FAM | forward | 200 |
| | | *GTTTCT*AGAACCATCCTCACCCTGCT | | reverse | |
| **DAT1 VNTR** | chr5:1393559-1394008(-) | TGTGGTGTAGGGAACGGCCTGAGA | 6-FAM | forward | 400 |
| | | TGTTGGTCTGCAGGCTGCCTGCAT | | reverse | |

| | | | | | |
|---|---|---|---|---|---|
| **ERα(TA)n** | chr6:151806472-151806594(+) | AACTATCCAAGATTATAGACGCATGA | NED | forward | 600 |
| | | *GTTTCT*AACATGCACACGCACATACA | | reverse | |
| **Erβ(CA)n** | chr14:64253529-64253650(-) | GTGCTGCGAGCAGAGATA | PET | forward | 800 |
| | | *GTTTCT*AATGAGTGGGCCTCCCTTAG | | reverse | |

[a] AR(GGN)n primers only used in singleplex PCR; all other primers combined in a multiplex PCR

[b] Chromosome number and genomic location of targeted sequence (orientation provided in brackets) according to UCSC version hg38 (http://genome.ucsc.edu/)

[c] The non-specific primer tail is underlined in Italics

[d] The final primer concentrations in the reaction mix

Aliquots of PCR products were diluted with Hi-Di formamide (AB), mixed with internal lane standard LIZ 600 v.2 (AB) and separated on the ABI 3500 Genetic Analyzer applying standard conditions. The number of repeats predicted by the GeneMapper ID-X software (AB) was in full agreement to the actual repeats determined by direct sequencing of PCR products using the BigDye Terminator Sequencing Kit v3.1 (AB) in selected DNA samples.

#### *Typing of the COMT Val158Met polymorphism*

SNaPshot minisequencing was applied for the typing of Val158Met variants in the COMT gene. Therefore, a 177 bp fragment of genomic DNA harboring the causative single nucleotide polymorphism (SNP rs4680) in its centre was amplified by PCR. The reaction mix comprised 5 ng template DNA, 1 x GeneAmp PCR buffer (AB), 0.25 mM each dNTP, 2.5 units AmpliTaq Gold polymerase (AB) and target specific primers (details provided in Table S2) in a total reaction volume of 25 µL. Thermal cycling was performed applying the Veriti cycler (AB) and conditions as follows: 95 °C for 5 min; 35 cycles of 95 °C for 15 seconds, 59 °C for 30 seconds and 72 °C for 1 minute; final extension at 72 °C for 5 minutes.

**Table S7. Primer set used for PCR of the COMT fragment**

| Marker | Location[a] | Primer sequence 5’-3’ [b] | Orientation | Conc. (nM)[c] |
|---|---|---|---|---|
| **COMT** | chr22:19963623-19963799(+) | GGGCCTACTGTGGCTACTCA | forward | 400 |
| | | GCCCTTTTTCCAGGTCTGA | reverse | |

[a] Chromosome number and genomic location of targeted sequence (orientation provided in brackets) according to UCSC version hg38 (http://genome.ucsc.edu/).

PCR products were purified from excess primers and dNTPs by ExoSAP-IT (Thermo Fisher) treatment following manufacturer’s recommendations. Minisequencing was conducted on a Veriti thermal cycler (AB) in a total volume of 10 µL containing 3 µL of purified PCR product, 5 µL SNaPshot Multiplex Ready Reaction mix (Thermo Fisher) and 2 µL minisequencing primer (2 µM; Table S3). The cycling conditions

(25 cycles) were as follows: denaturation at 96 °C for 10 seconds, annealing at 50 °C for 5 seconds and extension at 60 °C for 30 seconds.

**Table S8. Minisequencing primer information**

| SNP sequence variation | Location[a] | Primer sequence 5’-3’ [b] | Orientation |
| --- | --- | --- | --- |
| **G>A** | chr22:19963728-19963747 | $\underline{(GATC)_4}$ GGATGGTGGATTTCGCTGGC | forward |

[a] Chromosome number and genomic location of primer binding site (orientation provided in brackets) according to UCSC version hg38 (http://genome.ucsc.edu/). The targeted SNP rs4680 is located at position chr22:19963748.

[b] The non-specific primer tail is underlined in Italics

ExoSAP-IT treatment was again applied for the clean-up of the minisequencing reaction. 5 µl of purified minisequencing reaction product was then mixed with 9.3 µL Hi-Di formamide (AB) and 0.2 µL of GeneScan-LIZ 120 internal size standard (AB). After a denaturing step for 5 min at 98 °C followed by cooling to 4 °C the fragments were separated on an ABI PRISM 310 Genetic Analyzer (AB) with POP4 polymer and analyzed with GeneMapper v3.2 software. Calling of SNP variants based on minisequencing was in full agreement to results from direct sequencing of PCR products in selected DNA samples.
